# Adaptive metabolic and functional properties of individual-specific atrial regions favor long-term maintenance of atrial fibrillation

**DOI:** 10.64898/2026.12.10.773136

**Authors:** Marinela Couselo-Seijas, Jorge G. Quintanilla, José Manuel Alfonso-Almazán, Haruka Toda, Ana Simón-Chica, Paula G. Socuellamos, Estefanía Núñez, Laura Cádiz, Sofía Trigo-Anca, Violeta Puche-García, Andrés Redondo-Rodríguez, Demetrio J. Santiago, Giulio La Rosa, Lucía López-Palomar, Alexia Ramos-Gutierrez, Peter Lee, Issam H. Abu-Taha, Florian Bruns, Lucía Romero, Alba García-Escolano, Manuel Marina-Breysse, Jose María Lillo-Castellano, Jesús Diz-Díaz, David Calvo-Cuervo, Carlos Morillo, Álvaro García-Osuna, Jordi Ordonez-Llanos, Rafael Barrero-Rodríguez, Daniel Enríquez-Vázquez, Carlos Torroja, Alberto Benguria, Ana Dopazo, Fátima Sánchez-Cabo, Adriana Ortega-Hernández, Dulcenombre Gómez-Garre, Moisés Rodríguez-Mañero, Eva Delpón, Ricardo Caballero, Julián Pérez-Villacastín, Dobromir Dobrev, Borja Ibáñez, José Jalife, Nicasio Pérez-Castellano, Javier Saiz, Jesús Vázquez, David Filgueiras-Rama

## Abstract

**Background:** Current evidence supports the role of a limited number of atrial regions, termed drivers, in sustaining persistent atrial fibrillation (PsAF). However, the intrinsic and adaptive mechanisms that define these regions remain incompletely understood. We aimed to demonstrate that distinct structural, electrophysiological, and bioenergetic features distinguish driver from non-driver regions during PsAF and to define the intrinsic regional determinants of driver localization.

**Methods:** Seventy pigs with PsAF underwent characterization of remodeling changes associated with AF progression and maintenance. Sham-operated (N=21) and healthy control animals (N=23) served as comparators. The translational relevance of AF remodeling was assessed against electrical, echocardiographic, and biomarker changes in AF patients (N=991). Pigs with self-sustained PsAF underwent invasive mapping to identify driver regions. Tissue samples from driver and non-driver sites were analyzed to determine the mechanisms underlying regional differences in AF dynamics.

**Results:** Pigs with AF developed atrial remodeling changes closely resembling those observed in patients at similar stages. In pigs, driver regions exhibited a preserved-voltage core surrounded by a lower-voltage fibrotic periphery, and enhanced *I*_K1_. In computational simulations, this integrated structural-electrophysiological substrate reproduced the activation rate gradients observed *in vivo*. Drivers showed preserved mitochondrial respiration and metabolic adaptation, characterized by lower reactive oxygen species production and reduced NLRP3 inflammasome expression compared with non-driver regions. Proteomic analyses further revealed enrichment of fatty acid metabolism and β-oxidation pathways, consistent with greater energetic efficiency in drivers. In healthy atria, regional differences in fibrosis, action potential duration, proteomic signatures, and lymphatic cell abundance were associated with preferential driver localization during PsAF.

**Conclusions:** Atrial regions sustaining PsAF exhibit a distinctive metabolic adaptation that preserves mitochondrial function and cardiomyocyte viability within a structural and electrophysiological substrate favoring fibrillatory dynamics. These findings identify metabolic resilience as a previously unrecognized feature of AF drivers and a key determinant of their localization and stability.

**CLINICAL PERSPECTIVE:** *What is new?:*

- Atrial regions associated with sustained atrial fibrillation (AF drivers) represent a biologically distinct substrate characterized by an integrated structural, electrophysiological, metabolic, and cellular phenotype.
- AF drivers are organized as preserved high-frequency myocardial cores bordered by a fibrotic transition zone that promotes complex fibrillatory conduction.
- Preserved mitochondrial function, resistance to oxidative stress, and enrichment of fatty-acid metabolism identify a previously unrecognized bioenergetic signature of AF drivers.
- Driver localization is favored by pre-existing regional atrial heterogeneity and further reinforced by persistent AF remodeling, indicating that drivers arise from the interaction between intrinsic substrate properties and disease progression.

*What are the clinical implications?:*

- This study provides a new biological framework for understanding the mechanisms that sustain long-term AF beyond conventional concepts of electrical and structural remodeling.
- The identification of voltage-preserved myocardial regions embedded within heterogeneous fibrotic tissue as preferential driver sites provides a mechanistic rationale for substrate-guided ablation beyond pulmonary vein isolation.
- The preserved bioenergetic phenotype of driver regions reveals novel therapeutic opportunities, supporting the development of antiarrhythmic strategies targeting metabolic processes.

## INTRODUCTION

Persistent atrial fibrillation (PsAF) and long-standing PsAF are the most prevalent forms of AF.^1^ Despite widespread use of catheter ablation, long-term rhythm control in these patients remains challenging,^2,3^ highlighting an incomplete understanding of the substrate sustaining AF. Growing experimental and clinical evidence indicates that PsAF can be maintained by a limited number of atrial regions, termed drivers,^4,5^ and that targeted ablation of these sites improves both AF termination and rhythm-control outcomes.^4,6–8^ Collectively, these findings suggest that AF drivers possess distinctive features that enable sustained rapid activation. Beyond their electrophysiological properties, driver regions may undergo adaptive metabolic remodeling that preserves cardiomyocyte homeostasis despite the increased energetic demands imposed by persistent high-frequency activation.^4,9^

The primary aim of this study was to elucidate the biological basis of atrial driver regions sustaining long-term PsAF. We hypothesized that AF drivers preferentially localize to atrial regions with distinctive structural, electrophysiological, metabolic, and cellular features that favor rapid activation. We further hypothesized that this driver phenotype is reinforced during PsAF progression by adaptive remodeling that preserves energetic homeostasis and cardiomyocyte viability under sustained high-frequency activity. To test this hypothesis, we established the translational relevance of a representative porcine model of PsAF by comparing its remodeling patterns with those observed in patients with AF. We then identified driver regions in pigs with PsAF using *in vivo* high-density mapping and characterized their structural, electrophysiological, bioenergetic, and molecular properties relative to non-driver regions. Computational simulations integrating the experimentally defined structural-electrophysiological substrate were performed to investigate how regional remodeling shapes AF dynamics. Finally, the intrinsic properties of preferential driver locations were assessed in healthy atria.

## METHODS

Animal procedures were approved by the local committees (Ref#PROEX097/17) and complied with institutional, Spanish (RD53/2013, ECC/566/2015) and European (2010/63/EU) regulations. Animal allocation, methodological details, and data availability are provided in Figure S1, the Supplemental Material, the Data Source File, and through dataset-specific accession numbers.

### Pig model of PsAF and follow-up studies

AF pigs (N=70) underwent implantation of a dual-chamber pacemaker with intracardiac leads positioned in the right atrial appendage and right ventricle. Ten to twelve days later, all animals underwent atrio-ventricular node ablation to prevent rapid atrioventricular conduction during atrial pacing or AF. AF was induced using an intermittent high-rate atrial pacing protocol enabling AF burden quantification and episode duration, as previously described.^4,10^ AF history was classified according to predefined milestones (Figure 1A): *i)* baseline, at the time of atrioventricular node ablation; *ii)* 50% AF burden; *iii)* 100% AF burden, when sinus rhythm occurred briefly before spontaneous protocol reactivation triggered another paroxysmal AF (PxAF) episode; *iv)* Six weeks at 100% AF burden; *v)* PsAF, defined as self-sustained AF lasting >7 days;^11^ and *vi)* final follow-up, including invasive atrial mapping and necropsy. Animals were evaluated every 3 weeks along the protocol. Peripheral blood samples were collected longitudinally for assessment of inflammation, fibrosis, and myocardial injury biomarkers. Coronary sinus samples and right atrial biopsies were obtained at baseline, after six weeks at 100% AF burden, and at final follow-up. In 31 animals with PsAF, plasma was additionally analyzed by targeted fatty-acid (FA) metabolomics.

**Figure 1.**
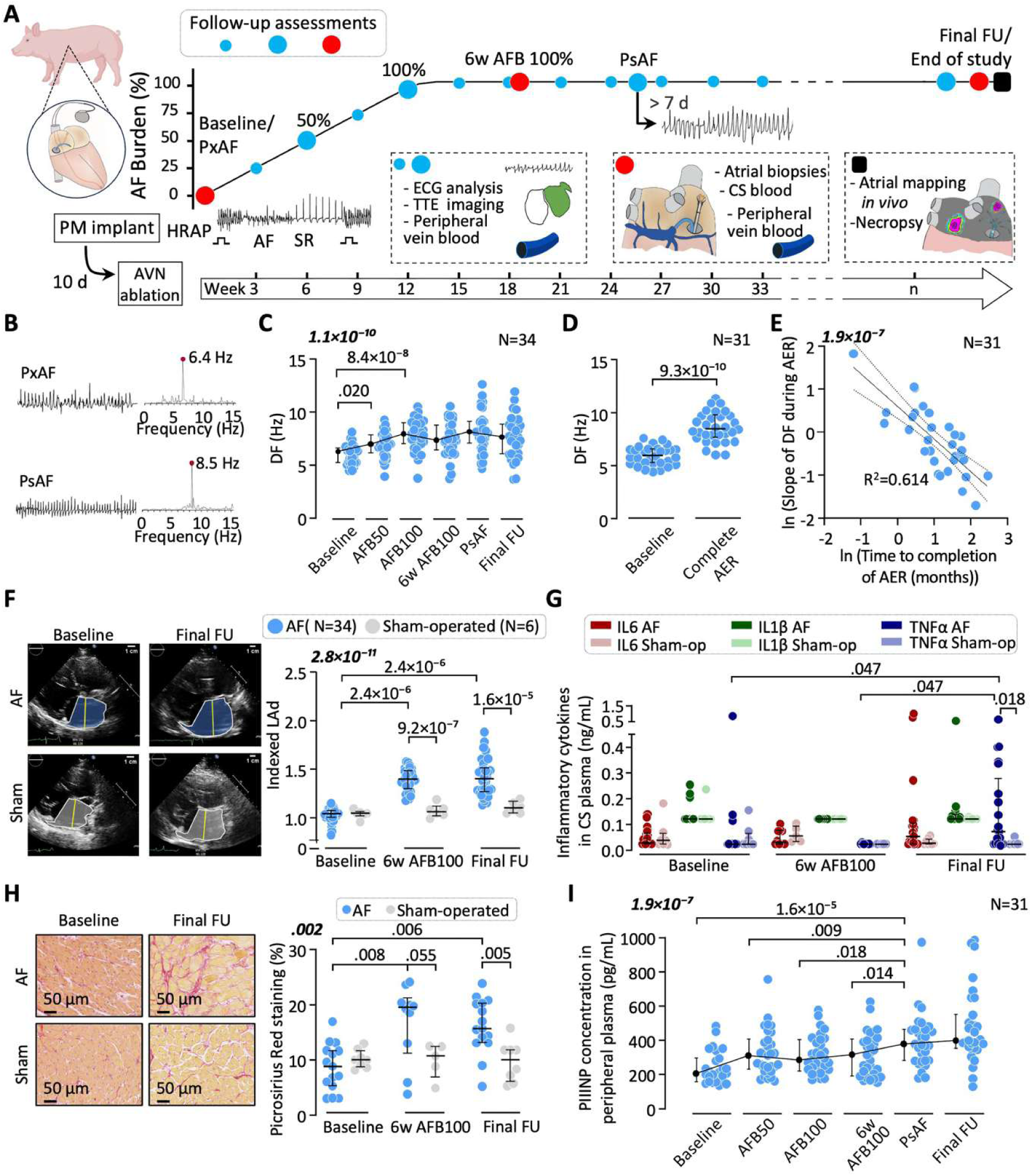
Characterization of atrial remodeling progression in a porcine model of persistent atrial fibrillation. **A,** Schematic view of the atrial fibrillation (AF) protocol, procedures and follow-up visits. Protocol landmarks (larger red and blue circles), occurring at animal-specific time-points: baseline, 50% and 100% AF burden (AFB50 and AFB100), 6 weeks at AFB100 (6w AFB100), first persistent AF (PsAF) episode lasting >7 days, and final follow-up visit (Final FU). **B,** Sample tracings of local bipolar atrial electrograms during paroxysmal AF (PxAF) and PsAF episodes. **C,** Time-course of dominant frequency (DF) values of AF tracings during follow-up. **D,** DF values at baseline and at individual-specific atrial electrical remodeling (AER) completion. **E,** Correlation between ln(slope of DF during AER) and ln(time to completion of AER) in pigs with AF. R^2^ was derived from simple linear regression; dotted lines indicate the 95% confidence interval of the regression line. **F, Left,** representative transthoracic echocardiography (TTE) snapshots to assess left atrial diameter (LAd). **Right,** indexed LAd in AF animals and sham-operated controls at each time-point. **G,** Plasma levels of proinflammatory cytokines in coronary sinus (CS) samples in AF animals and sham-operated controls at each time-point (AF N=22, Sham-op N=8 at baseline and final FU; AF N=10, Sham-op N=5 at 6w AFB100). **H, Left,** histopathological images of atrial biopsies stained with picrosirius red (40X). **Right,** interstitial fibrosis in AF animals and sham-operated controls at each time-point (AF, N=15 at baseline and final FU, N=10 at 6w AFB100; Sham-op, N=8 at baseline and final FU, N=5 at 6w AFB100). **I,** Time-course of peripheral plasma levels of collagen type III amino-terminal pro-peptide (PIIINP) during follow-up. Graphs depict individual values and median with interquartile range. Analysis was performed by mixed-effects model followed by Tukey’s test (C); Wilcoxon matched-pairs signed rank test (D); or Friedman test followed by paired Wilcoxon test for time-course comparisons and Mann-Whitney test for group comparisons (F-I). ***Bold faced italics*** indicate overall/global test *P* values. AVN: atrioventricular node; ECG: electrocardiogram; FU: follow-up; HRAP: high-rate atrial pacing; IL1β: Interleukin-1β; IL6: Interleukin-6; PM: Pacemaker; Sham-op: sham-operated; SR: sinus rhythm; TNFα: Tumor necrosis factor-α.

Animals underwent high-density electroanatomical mapping during PsAF to identify AF driver regions and characterize the underlying voltage substrate. Driver regions were defined as sites with median instantaneous frequency modulation (iFM_median_) values within the highest 30% and activation rates exceeding those of the surrounding tissue, as previously reported.^4^ Bipolar voltage mapping during AF was performed as described by Qureshi *et al*.^12^ Functional relevance of driver sites was assessed by comparing acute AF termination after driver-region ablation in an independent cohort of 12 animals with PsAF, previously reported by our group,^4^ with non-driver ablation in five animals from the present study (Table S1).

Sham-operated controls (N=21) underwent the same procedures and follow-up, except atrial pacing and AF mapping. An additional group of healthy control animals (N=23) was used to assess growth-related atrial remodeling and intrinsic electrophysiological, structural, and metabolic characteristics associated with potential driver locations.

Invasive procedures were performed under mechanical ventilation following intramuscular premedication (ketamine 20 mg/kg; midazolam 0.5 mg/kg), endotracheal intubation, and maintenance with 2% sevoflurane. Premedication was also used during follow-up assessments and blood collection.

### Euthanasia and tissue collection

Under the same premedication and ventilation protocol, anesthesia was maintained with 3% sevoflurane, with an intravenous fentanyl bolus (0.005 mg/kg) for analgesia during sternotomy and euthanasia via heart excision. In PsAF animals, atrial samples were collected from driver and non-driver regions guided by individual iFM_median_ maps. In controls and sham-operated animals, samples were classified according to regional driver prevalence observed in PsAF animals.

### High-resolution respirometry

Mitochondria were isolated from driver and non-driver regions of 10 animals with PsAF and from corresponding regions from healthy controls (N=10). Mitochondrial respiration and H₂O₂-derived reactive oxygen species (ROS) production were quantified using high-resolution respirometry (Oroboros Oxygraph-2k).

### Whole-cell patch-clamp

Whole-cell recordings of inward rectifier K^+^ current (*I*_K1_) and sodium current (*I*_Na_) were performed in isolated atrial cardiomyocytes from driver and non-driver regions of eight animals with PsAF. ^13^ Action potentials were recorded using current clamp.

### Quantitative high-throughput proteomics

Protein extracts of serial atrial biopsies during AF progression (N=6) and terminal atrial tissue samples from PsAF (N=10) and sham-operated animals (N=9) were analyzed by liquid chromatography-tandem mass spectrometry (LC/MS-MS). Longitudinal samples were processed using a tandem mass tags (TMT)-based workflow, whereas terminal samples were analyzed by data-independent acquisition (DIA). Protein identification was performed against the pig proteome database (pig_202306_pro-sw-tr.fasta), and quantification using the weighted spectrum, peptide, and protein (WSPP) and the Generic Integration Algorithm,^14,15^ implemented in the iSanXoT software package.^16,17^ Functional categorization was performed using the DAVID Gene Functional Classification Tool.^18^

### Single-cell and single-nucleus RNA-sequencing analyses

Endothelial-cell (EC) populations were analyzed in driver and non-driver regions of five animals with PsAF and three sham-operated controls. Tissue processing, library generation, sequencing, and primary analyses were performed as previously reported.^8^ The complete dataset, including all animals, is available under accession number E-MTAB-18044. Single-nucleus RNA-sequencing (snRNA-seq) was performed on flow-sorted DRAQ5⁺ nuclei isolated from frozen cardiac tissue and processed using the 10x Genomics Chromium platform following standard snRNA-seq protocols.^8^

### Optical mapping in healthy controls

Optical mapping was performed in isolated heart preparations from seven healthy controls to assess intrinsic regional differences in action potential duration (APD) according to driver prevalence during PsAF.^19^ Hearts were loaded with di-4-ANEQ(F)PTEA (University of Connecticut, Farmington, CT, USA) and transmembrane voltage was recorded at pacing cycle lengths of 300, 200 and 180 ms.^20^

### Computational simulations

The structural-electrophysiological substrates of driver and non-driver regions were reproduced in a simplified 2D computational model based on the Courtemanche-Ramirez-Nattel human atrial model.^21^ Fibrotic remodeling was parameterized from high-density voltage maps, whereas electrical properties incorporated published AF remodeling data,^22^ together with experimentally derived regional differences in *I*_K1_ and *I*_Na_. Simulations assessed the contribution of regional remodeling to fibrillatory dynamics.

### Atrial remodeling and blood biomarker assessment in AF patients

Atrial remodeling was evaluated across AF stages. Dominant frequency (DF) analysis was used as a quantitative measure of atrial activation rate and atrial electrical remodeling (AER) progression.^23^ Intracardiac atrial electrograms were obtained from individuals with implanted cardiac devices enrolled at 51 centers in Spain. Left atrial size and blood biomarkers were analyzed in an independent cohort with PxAF or PsAF undergoing pharmacological cardioversion or catheter ablation, with blood samples collected before rhythm-control interventions. All studies complied with the Declaration of Helsinki, and all patients provided written informed consent.

### Statistical analyses

Data are presented as median and interquartile range or mean±standard deviation, as appropriate, unless otherwise stated. Normality was assessed with the Shapiro-Wilk test. Group comparisons were performed using parametric or non-parametric tests according to data distribution and study design, including paired or unpaired *t*-tests, Mann-Whitney, Wilcoxon, Kruskal-Wallis, Friedman, and mixed-effects models with appropriate post hoc correction. Associations were assessed by simple linear regression or Spearman correlation. Proteomic analyses used a two-tailed one-sample *t*-test or moderated *t*-tests (limma), as appropriate. EC composition was analyzed using Wilcoxon matched-pairs tests or generalized linear mixed models. Patient characteristics were compared using Kruskal-Wallis and chi-square or Fisher-Freeman-Halton exact tests. *P*<0.05 was considered statistically significant. Analyses were performed using R (v4.6.0), RStudio, or GraphPad Prism (v9.0.0). DF-R had full access to all study data and takes responsibility for its integrity and analysis.

## RESULTS

### Pigs and patients with AF exhibit similar remodeling changes at comparable disease stages

In the porcine model, AF progression was characterized by AER, with the DF of atrial electrograms progressively increasing from early PxAF episodes to a plateau corresponding to complete AER (Figure 1B-1D). The time to complete AER was animal-specific (3.0 [1.6, 5.6] months) and correlated with the rate of DF increase (dDF/dt) (Figure 1E). AF was also accompanied by progressive left atrial dilation (Figures 1F and S2A, S2B) and increased atrial expression of inflammatory cytokines relative to sham-operated controls at final follow-up (Figure S2C). Tumor necrosis factor-α levels increased in coronary sinus plasma samples (Figure 1G), whereas peripheral inflammatory biomarkers remained unchanged (Figure S2D). Structural remodeling was characterized by increasing interstitial fibrosis (Figure 1H), early upregulation of collagen genes (Figures S2E, S2F), and time-dependent changes in circulating fibrosis biomarkers (Figures 1I and S2G, S2H), consistent with increasing fibrosis complexity during AF progression.^24^ Proteomic profiling revealed stage-dependent enrichment of fibrosis- and extracellular matrix-related proteins during the transition to PsAF (Figure S3A, S3B). Fibrosis progression during AF was associated with evidence of atrial cardiomyocyte injury, evidenced by increased plasma levels of high-sensitivity cardiac troponin T (hs-cTnT) compared with sham-operated controls (Figures S4A and S4B). Neither left ventricular expression of the proapoptotic mediator BCL2-associated X protein (BAX) nor left ventricular ejection fraction differed between AF animals and sham-operated controls, supporting a predominantly atrial origin of the observed injury (Figures S4C and S4D).

Similar remodeling patterns were observed in patients. Among 830 individuals with device-detected AF (66.9±11.4 years; Figure S5A-C and Table S2), time to complete AER was likewise patient-specific and comparable to that observed in pigs (3.2 [1.1, 6.6] months; Figure S5D). In an independent cohort of 161 patients without major comorbidities (55.0±10.2 years; Figures S5E, S5F and Table S3),

PsAF was associated with larger left atrial dimensions (Figure S5G). Unlike the longitudinal biomarker assessment performed in pigs, analyses in patients were cross-sectional and therefore unable to capture individual trajectories (Figure S5G-J). Despite this limitation, peripheral plasma inflammatory biomarkers remained unchanged among patient groups (Figure S5I). Overall, the concordant patterns of electrical remodeling and atrial dilation observed in pigs and patients support the translational relevance of the porcine model.

### Driver regions during PsAF show distinct structural signatures

The functional relevance of driver regions was confirmed by catheter ablation, which terminated AF in 11 of 12 pigs with PsAF (4.1 [2.8, 5.2] months; Figure S6).^4^ In contrast, ablation of non-driver regions failed to terminate PsAF in five additional animals despite similar AF duration (4.5 [3.6, 5.5] months) and ablated tissue extent (Figure S7).

In a separate cohort of 12 pigs with long-lasting PsAF episodes of 9.8 [9.1, 11.8] months, voltage mapping and Picrosirius Red histology were used to characterize the underlying substrate. Driver regions were subdivided into a driver core (top 15% of iFM_median_) and a periphery (top 15%-30% of iFM_median_) located between the core and non-driver tissue (Figures 2A and S8). High-density voltage maps (3944 [3112, 4541] valid points) showed that driver cores transitioned toward non-driver tissue through the driver periphery, characterized by a greater proportion of tissue with low bipolar voltage (<0.37 mV)^12^ during AF (Figure 2B). Driver cores, in turn, consisted predominantly of preserved-voltage tissue (≥0.37 mV), consistent with more viable myocardial tissue. Notably, iFM_median_ values during PsAF strongly correlated with the proportion of preserved-voltage tissue within the driver core (R^2^=0.716, *P*=5.2×10⁻⁴, Figure 2C), linking driver-core preservation to higher local activation frequencies. Histological analyses guided by *in vivo* electro-anatomical mapping confirmed greater fibrosis in the driver periphery than in either the driver core or non-driver regions (Figures 2D, 2E).

**Figure 2.**
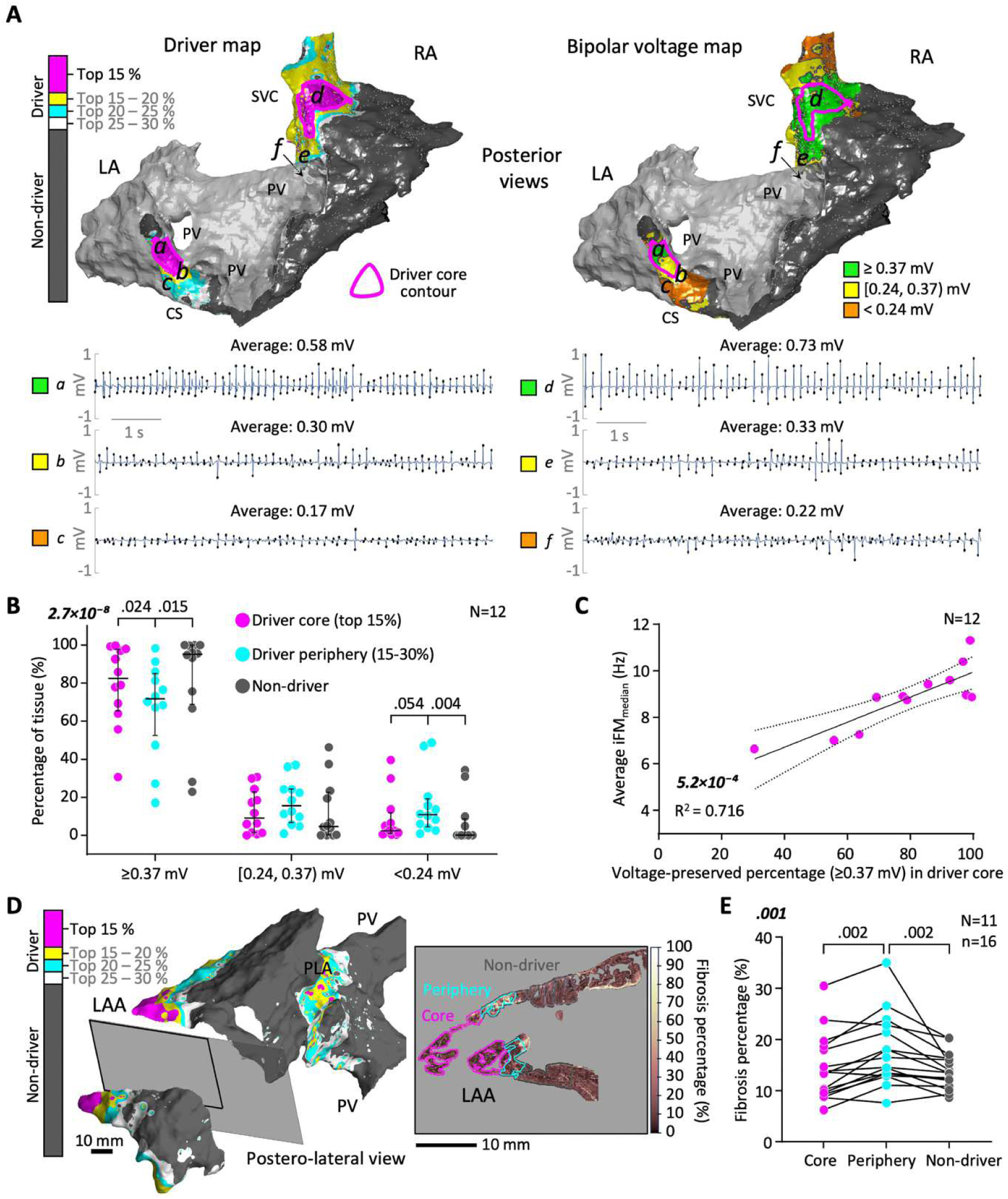
Bipolar voltage and histological characterization of AF driver regions in pigs with persistent atrial fibrillation. **A,** Upper row, representative driver map (left) and corresponding color-code bipolar voltage map (**right**) at the driver core (the highest 15% of median instantaneous frequency modulation [iFM_median]_ values) and driver periphery (15-30% iFM_median_) in a pig with long-lasting persistent atrial fibrillation (10.0 months in self-sustained PsAF). **Bottom,** bipolar electrograms from the six sites marked on both maps classified by voltage category (green, ≥0.37 mV; yellow, [0.24, 0.37) mV; orange, <0.24 mV), together with their average peak-to-peak voltage. **B,** Comparison of the percentage of tissue between driver cores, their peripheries, and non-driver regions according to bipolar voltage distribution in animals with long-lasting PsAF. **C,** Correlation between mean iFM_median_ and the percentage of voltage-preserved tissue (≥0.37 mV) within driver cores. **D, left,** representative driver map of the left atrium (LA) from a PsAF animal showing the location of a histological tissue section. **Right,** high-magnification histological image used to quantify tissue fibrosis in three regions outlined as driver core (magenta), driver periphery (cyan; a transition band of tissue spanning both sides of the driver border) and non-driver (gray), from the same animal. **E,** Fibrosis percentage across driver (core and periphery) and non-driver regions. Graphs show median and interquartile range (B), mean line with 95% confidence interval (C), and individual paired values connected by region (E). Statistical differences were assessed by the Friedman test followed by post-hoc paired Wilcoxon test (B, E). R² value was derived from simple linear regression. CS: coronary sinus; LAA: left atrial appendage; PLA: posterior left atrium; PV: pulmonary vein; RA: right atrium; SVC: superior vena cava.

Molecular pathways associated with these structural differences were assessed in tissue samples from driver and non-driver regions. The driver periphery was excluded because its precise localization relative to the *in vivo* electro-anatomical maps during tissue sampling was not always feasible owing to the narrow transition between regions. No differences were observed in canonical suppressor of mothers against decapentaplegic (Smad)-dependent fibrotic signaling or in Ski-related novel protein N (SnoN)-mediated negative feedback regulation of transforming growth factor-β signaling (Figure S9A-C).^25^ In contrast, driver regions exhibited significantly greater activation of the Smad-independent Janus kinase/signal transducer and activator of transcription (JAK/STAT) pathway compared with non-driver regions (Figure S9D-F).

Intrinsic regional differences in fibrosis were assessed in the atria of sham-operated controls using driver prevalence data from 43 animals undergoing *in vivo* mapping during PsAF (Figure S10A and Table S4). Among the seven atrial regions analyzed, the coronary sinus and adjacent posterior left atrial wall (PLA-CS), the region most frequently harboring drivers, exhibited the highest intrinsic interstitial fibrosis, although no pairwise comparison remained significant after multiple testing correction (Figure S10B, S10C). Nevertheless, regions with high driver prevalence (>40%) showed greater interstitial fibrosis than regions with lower driver prevalence (9.7% [6.5, 12.1] *vs*. 5.9% [3.2, 9.4], N=6, *P*=0.031; Figure S10D), supporting a potential contribution of pre-existing structural heterogeneity to driver localization.

### Enhanced *I*_K1_ defines the electrophysiological phenotype of PsAF driver regions

Immunoblotting analyses in samples from 12 animals with PsAF revealed significantly higher expression of the *I*_K1_ channel-forming subunits K_ir_2.2 and K_ir_2.3 in driver than in non-driver regions (Figure 3A, 3B). In contrast, K_ir_2.1 expression did not differ by driver status or atrial location (Figures 3C and S11A). K_ir_2.2 and K_ir_2.3 expression segregated according to functional role during PsAF rather than anatomical location (Figure S11B, S11C). By contrast, expression of the acetylcholine-dependent inward rectifier K^+^ current (*I*_K,ACh_) channel-forming subunits K_ir_3.1 and K_ir_3.4 was similar between driver and non-driver regions (Figure S12). Voltage-clamp recordings from five animals with PsAF demonstrated a greater outward *I*_K1_ component in driver-region cardiomyocytes than in non-driver cardiomyocytes (Figure 3D, 3E). Consistent with these findings, driver-region cardiomyocytes exhibited a shorter action potential duration at 90% repolarization (APD_90_) than non-driver cardiomyocytes (1-Hz pacing: 297.9 [206.5, 368.4] *vs* 492.8 [407.3, 576.5] ms, *P*=0.022; Figure 3F), whereas resting membrane potential did not differ between groups (Figure 3G).

**Figure 3.**
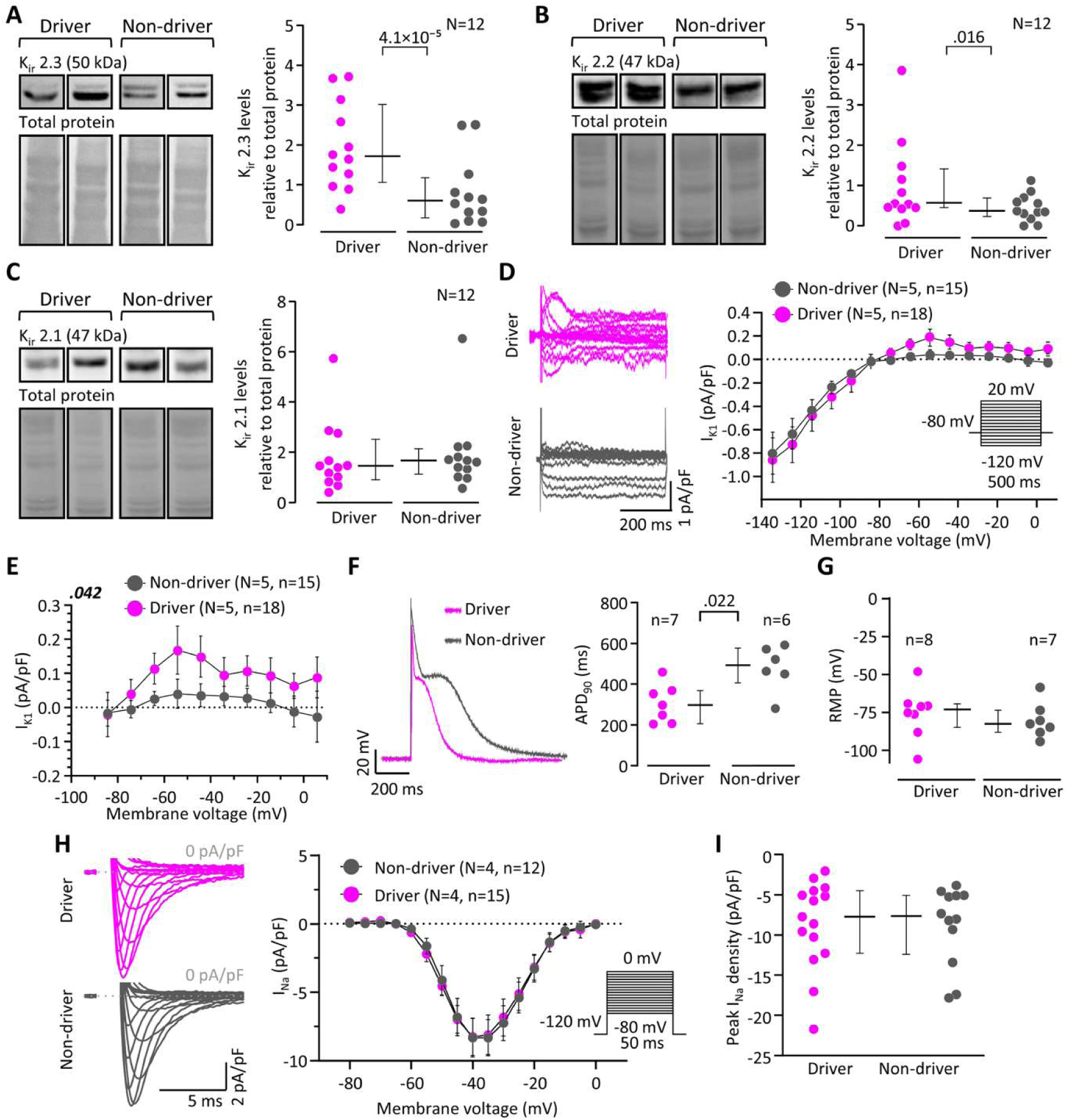
Electrophysiological remodeling of driver and non-driver regions during persistent atrial fibrillation. **A-C,** Representative Western blots (left) and protein expression comparisons (right) of the inward rectifier potassium current (*I*_K1_) channel-forming subunits Kir2.3 (A), Kir2.2 (B) and Kir2.1 (C) between driver and non-driver regions of animals with long-lasting persistent atrial fibrillation (PsAF; 9.6 [8.2, 11.7] months in self-sustained PsAF). Protein band intensity was normalized to total protein staining for each sample. **D, Left,** *I*_K1_ traces recorded in representative driver and non-driver cardiomyocytes. **Right,** current-voltage (I-V) relationship of *I*_K1_ in cardiomyocytes from driver and non-driver regions of animals with PsAF (voltage-clamp protocol shown in inset: holding potential -80 mV, 500-ms steps from -120 to 20 mV). **E,** Outward component of *I*_K1_ current-voltage relationship expanded from D in cardiomyocytes from driver and non-driver regions. **F,** Representative tracings (left) and comparison (right) of action potential duration at 90% repolarization (APD_90_) between cardiomyocytes from driver and non-driver regions at 1-Hz pacing. **G,** The same comparison as in F for resting membrane potential (RMP). **H,** Representative raw sodium current (*I*_Na_) tracings (left) and the corresponding mean current-voltage (I-V) relationship of *I*_Na_ density comparing driver and non-driver regions (voltage-clamp protocol shown in the inset: holding potential -120 mV, 50-ms pulses from -80 to 0 mV; series resistance compensation 70%, 20-µs lag). **I,** Peak *I*_Na_ density. Graphs depict individual values with median and interquartile range, except in D, E and H, where data are presented as mean ± SEM. Statistical comparisons were performed using paired *t* tests (A, C), Wilcoxon matched-pairs signed-rank test (B), Mann-Whitney tests (F, G), or linear mixed-effects models with cells nested within animals (D, E, H, I). Statistical significance was defined as *P*<0.05.

Immunoblotting revealed lower Na_v_1.5 expression in driver regions, although reduced expression was also observed in left atrial appendage (LAA) samples irrespective of driver status (Figure S13A, S13B). Despite these differences, functional analyses in four animals with PsAF showed no significant differences in *I*_Na_ amplitude between driver- and non-driver-region cardiomyocytes (Figure 3H, 3I). However, sodium-channel gating exhibited a hyperpolarizing shift in the steady-state availability half-inactivation voltage (V_50_) of driver-region cardiomyocytes (*P*=0.034; Figure S13C, S13D). Single-cell simulations indicated that this shift minimally affected repolarization in a driver electrical background characterized by enhanced *I*_K1_ (+2.4% APD_90_), whereas the same gating change increased APD_90_ by 18.3% in a non-driver background (Figure S14).

Simulations combined a voltage map-derived fibrotic substrate (Figures 2B and S15A) with different ion-channel remodeling scenarios (Table S5, Figure S15B-S15F). Models assuming identical electrophysiological remodeling across driver and non-driver regions failed to reproduce regional iFM gradients. In contrast, a 54% lower *I*_K1_ in non-driver than in driver regions, without other electrophysiological differences, reproduced the experimentally observed 39.5% APD shortening (Figure 3F) and the regional iFM gradients (Figure S15D). Increasing *I*_K,ACh_ alone failed to generate these gradients (Figure S15E), although it reduced the *I*_K1_ difference required for their emergence (Figure S15F, Table S5). Only large differences in L-type Ca^2+^ current (*I*_Ca,L_) (>280%) reproduced regional iFM gradients (Table S5).

Intrinsic regional differences in APD were assessed in isolated heart preparations from seven healthy controls. Transmembrane voltage mapping revealed shorter epicardial APDs in regions most frequently associated with drivers during PsAF than in regions with low driver prevalence (e.g., 180-ms pacing: 126.5 [123.0, 128.5] ms *vs* 131.1 [127.0, 135.6] ms, *P*=1.1×10⁻⁴; Figure S16).

### Driver regions preserve mitochondrial respiratory function during PsAF

In high-resolution respirometry studies (Figure 4A, 4B), mitochondria from driver regions of 10 animals with 9.4 [8.1, 12.4] months of PsAF exhibited significantly greater respiratory flux during oxidative phosphorylation (OXPHOS_CI_; CI: complex I), non-phosphorylating respiration (LEAK_CI_), and maximal electron transport chain capacity (ETC_CI_) than those from non-driver regions (Figure 4C). Driver-region mitochondria generated fewer H_2_O_2_-derived ROS relative to oxygen consumption across respiration states (Figure 4D), whereas the respiratory control ratio did not differ between regions (Figure 4E). Driver regions also exhibited higher mRNA expression of peroxisome proliferator-activated receptor gamma coactivator-1α (PGC-1α), a transcriptional regulator of mitochondrial biogenesis and cellular responses to oxidative stress,^26^ than non-driver regions (Figure 4F). In addition, microRNA (miR)-9-5p expression was significantly lower in driver regions (Figure 4G), supporting lower oxidative stress and inflammatory signaling.^27^ Consistently, expression of the ROS-activated NOD-, LRR-, and pyrin domain-containing protein 3 (NLRP3) inflammasome mRNA did not differ significantly (*P*=0.078; Figure 4H), whereas its protein expression was lower in driver than in non-driver regions (*P*=0.008; Figure 4I).

**Figure 4.**
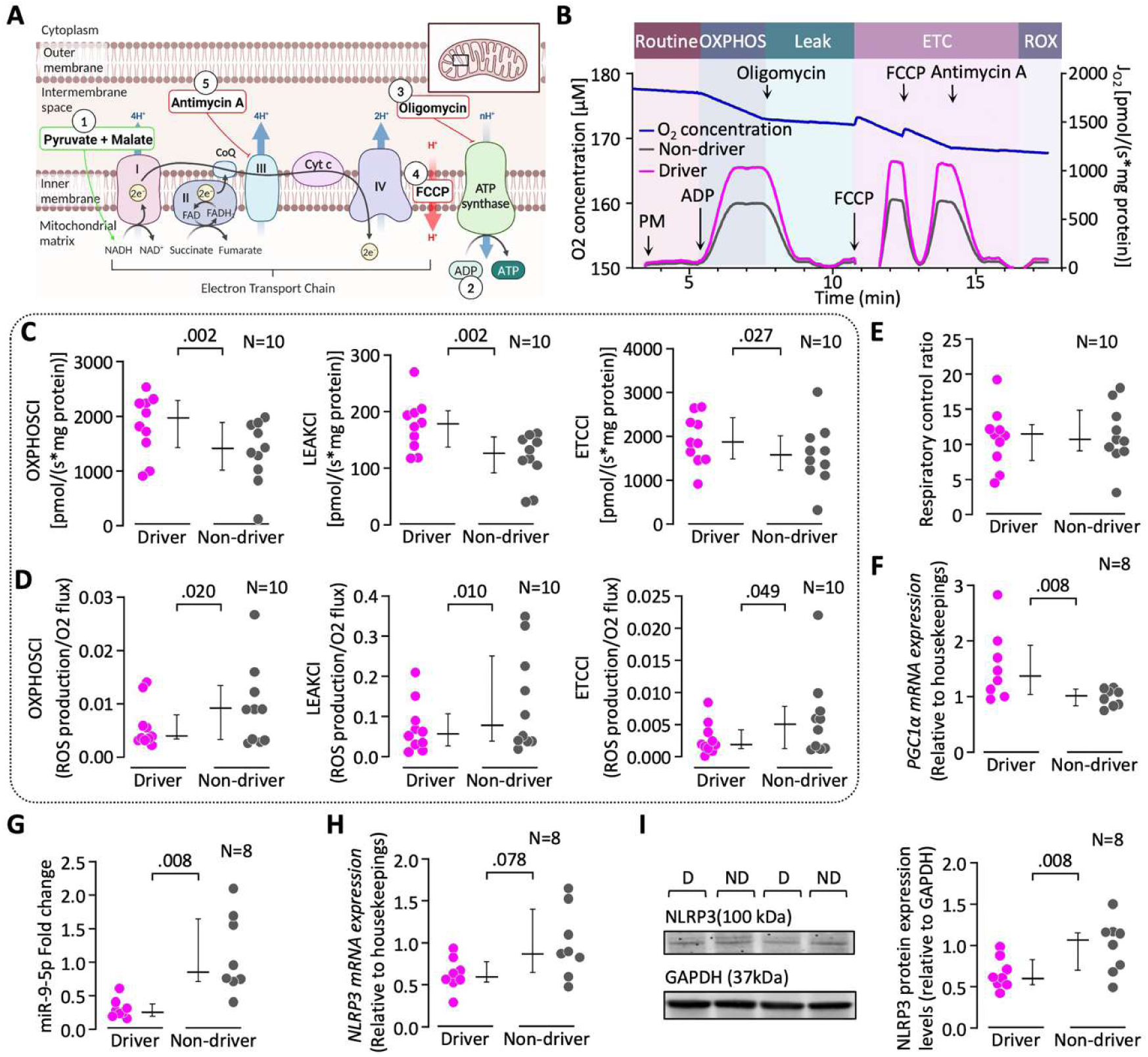
Mitochondrial function, oxidative stress and inflammatory signaling in driver and non-driver regions during persistent atrial fibrillation. **A,** Schematic of the mitochondrial electron transport chain (BioRender.com) showing the substrates (green) and inhibitors (red) used in high-resolution respirometry experiments in isolated mitochondria. **B**, Representative respiration traces (Oroboros Oxygraph-2K) from driver and non-driver mitochondria isolated from animals with persistent atrial fibrillation (PsAF); arrows indicate the addition of substrates and inhibitors (blue: O_2_ concentration; pink/gray: oxygen flux in driver/non-driver mitochondria). **C**, Oxygen consumption in the oxidative phosphorylation state (OXPHOS_CI_; ADP, 2.5 mM), non-phosphorylating respiration state (LEAK_CI_; oligomycin, 10 nM), and maximal electron transport chain capacity (ETC_CI_; FCCP, 2 μM). **D**, Corresponding H_2_O_2_-derived reactive oxygen species (ROS) production from respiratory states in C normalized to oxygen consumption. **E**, Comparison of respiratory control ratio (RCR) between driver and non-driver mitochondria. **F**, Comparison of PGC-1α mRNA expression between driver and non-driver regions. **G**, Comparison of miR-9-5p expression between driver and non-driver regions. **H**, Comparison of NLRP3 mRNA expression between driver and non-driver regions. **I**, **Left**, representative Western blots for NLRP3 and GAPDH. **Right**, corresponding protein quantification comparing driver (D) and non-driver (ND) regions. Graphs show individual values with median and interquartile range. Statistical differences were assessed using the Wilcoxon matched-pairs signed-rank test. ADP: adenosine diphosphate; FCCP: carbonyl cyanide-4-(trifluoromethoxy)phenylhydrazone; GAPDH: glyceraldehyde-3-phosphate dehydrogenase; NLRP3: NOD-, LRR-, and pyrin domain-containing protein 3; PGC-1α: peroxisome proliferator-activated receptor gamma coactivator-1α; PM: pyruvate and malate; ROX: residual oxygen consumption.

Intrinsic regional differences in mitochondrial respiration were assessed in fresh samples from 10 healthy controls. Mitochondria from regions most frequently associated with drivers during PsAF (PLA-CS, LAA, and the posterior right atrium superior vena cava junction [PRA-SVC]; Figure S10A) exhibited lower OXPHOS_CI,_ LEAK_CI,_ and ETC_CI_ than those from a low-driver-prevalence region (right atrial free wall [RA_FW_], Figure S17A). Baseline ROS production and respiratory control ratio did not differ between regions (Figure S17B, S17C).

Compared with healthy controls, OXPHOS_CI_ and ETC_CI_ were preserved in driver regions during PsAF (*P*=0.11 for both) but reduced in non-driver regions (*P*=7.3 × 10⁻⁴ and *P*=0.009, respectively). LEAK_CI_ was higher in driver regions (*P*=0.035) and lower in non-driver regions (*P*=0.001) (Figure S17D), suggesting that reversal of the driver/non-driver relationship in PsAF mainly reflects impaired mitochondrial respiration in non-driver regions.

### Driver regions display a distinct proteomic signature enriched in FA metabolism

Proteomic analysis of paired driver and non-driver regions from 10 animals with PsAF identified 651 differentially abundant proteins (*P*<0.05), with metabolic processes representing the largest functional category (23.5%; Figure 5A). To assess associations between driver activity and circulating FAs, targeted quantification of 10 FAs (Table S6) was performed in plasma from 31 animals with PsAF. None correlated with the driver-core iFM (Figure 5B). Likewise, circulating FA levels did not differ between animals in the lower and upper terciles of driver-core iFM (≤7.20 Hz, N=11 and >9.35 Hz, N=10, respectively; Figure 5C). Among metabolic pathways, FA metabolism showed the greatest enrichment in driver regions (mean standardized log_2_ ratio [*Zq*] 1.15, 24 proteins), exceeding glycolysis (Zq 0.50, 6 proteins). Proteins related to electron transport and oxidative phosphorylation, oxidative stress responses and anti-apoptotic pathways were also more abundant in driver regions, whereas pro-apoptotic proteins were comparatively underrepresented (Figure 5D).

**Figure 5.**
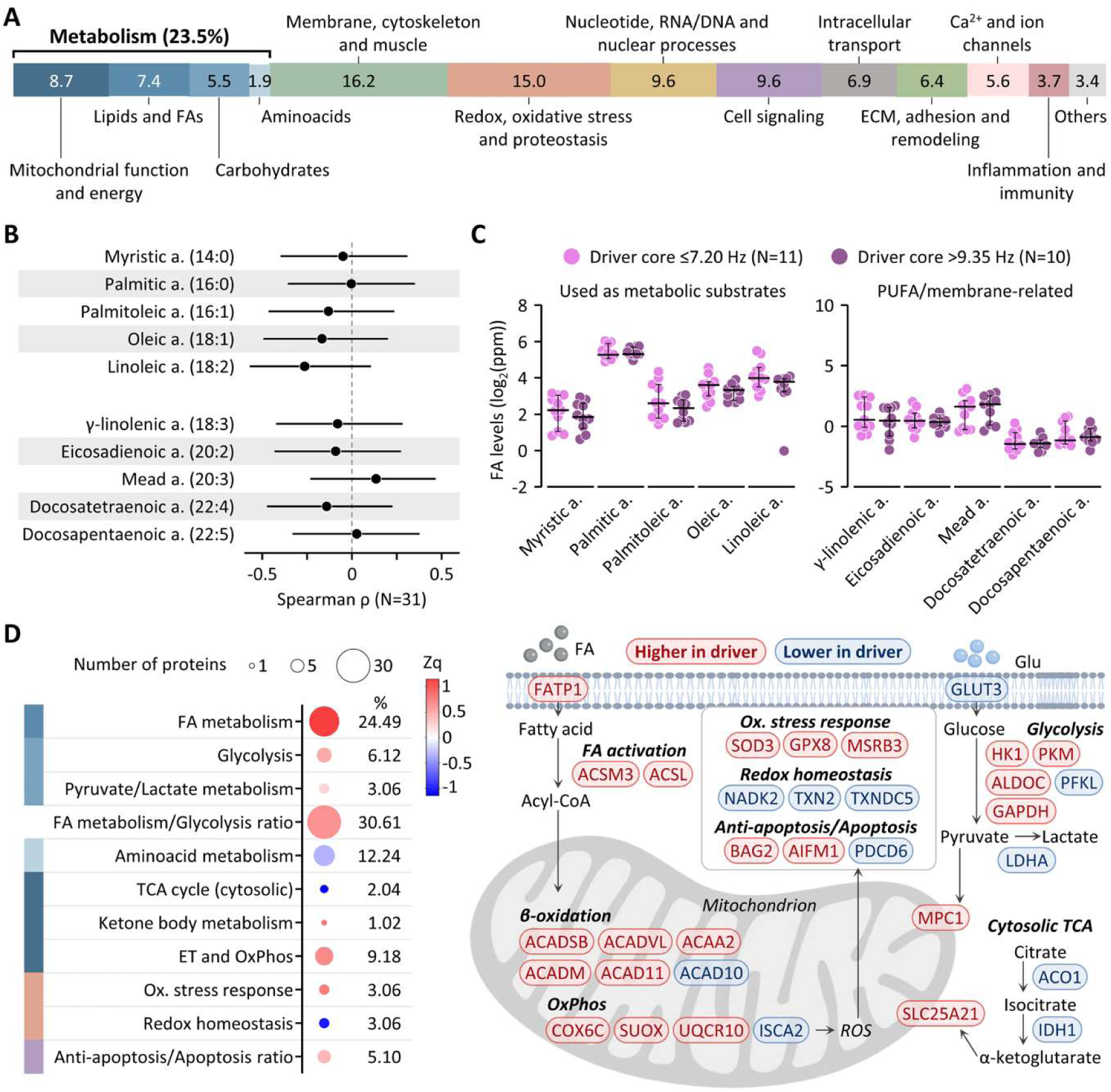
Driver regions display a distinct energy metabolism-related proteomic signature during persistent atrial fibrillation. **A,** Functional annotation of proteins identified by data-independent acquisition proteomics that exhibited differential abundance between paired driver and non-driver regions from animals with persistent atrial fibrillation (9.5 [8.4, 11.0] months in self-sustained PsAF, N=10). Among the 622 functionally annotated proteins showing differential abundance, 23.5% were associated with metabolic processes. **B,** Spearman correlation (ρ, 95% confidence interval) between circulating plasma fatty acid (FA) levels at the end of follow-up and mean iFM_median_ of driver cores in animals with PsAF (8.1 [5.8, 10.0] months in self-sustained PsAF, N=31). **C,** Comparisons of circulating FA levels between animals in the lower and upper tertiles of driver-core iFM (≤7.20 Hz, N=11 and >9.35 Hz, N=10, respectively). Data are shown as individual values with median and interquartile range. **D, Left,** mean *Zq* of differentially abundant proteins assigned to selected functional processes (N=10). Dot size indicates the number of proteins; dot color indicates increased (red) or decreased (blue) abundance in driver regions; % indicates the proportion of proteins across the represented processes. **Right,** schematic representation of these processes and their differentially abundant proteins (gene symbols: red, increased; blue, decreased). The full protein names are provided in the Data Source File. Zq: standardized log_2_ ratio of driver versus non-driver regions within each animal (standard deviation units). Differential abundance was defined as *P*<0.05 by one-sample *t* test of Zq (A, D). Spearman correlation (B) and Mann-Whitney test (C) were used for statistical analyses; none reached statistical significance. a.: acid; CoA: coenzyme A; ECM: extracellular matrix; ET: electron transport; Glu: glucose; iFM_median_: median instantaneous frequency modulation; Ox.: oxidative; OxPhos: oxidative phosphorylation; ppm: parts per million; PUFA: polyunsaturated fatty acids; ROS: reactive oxygen species; TCA: tricarboxylic acid.

In paired comparisons from nine sham-operated animals, potential driver and non-driver regions differed in 567 proteins, 24.9% of which were assigned to metabolic processes (Figure S18A). FA metabolism remained the most enriched metabolic category in driver regions, although less prominently than in PsAF (FA metabolism/glycolysis Zq ratio: 0.10 *vs* 0.65, respectively; Figures S18B and 5D). These findings indicate that proteome-derived metabolic signatures within driver-prone regions are present before AF initiation and become more pronounced during PsAF. Consistent with this interpretation, 390 proteins showed differential abundance exclusively in PsAF animals, with metabolic processes accounting for 23.1% of the affected proteins (Figure S18C).

### Driver regions are characterized by a distinct endothelial cell profile

Single-cell RNA sequencing (scRNA-seq) data from five animals with PsAF were used to overcome the limited resolution of conventional platelet and endothelial cell adhesion molecule 1 (PECAM1) immunohistochemistry for identifying different EC types (Figure 6A-C). Consistent with this limitation, PECAM1 immunostaining revealed no differences in total vascular density between driver and non-driver regions (Figure 6B). However, scRNA-seq (Figure 6D) uncovered marked differences in EC clusters. Lymphatic ECs were almost exclusively detected in driver regions (6.2% vs. 0.02%; *P*=0.004 at the cell level), whereas endocardial ECs were enriched in non-driver regions (Figures 6E-G and S19). The relative distribution of arterial, capillary, and venous EC subtypes did not differ between regions (Figures S20 and S21). Findings on EC clusters were confirmed by snRNA-seq in one of these animals (Figure S22). Corresponding regions from three sham-operated controls showed a comparable EC distribution, with lymphatic ECs restricted to putative driver regions and endocardial ECs enriched in non-driver regions, whereas vascular EC subtypes did not differ between regions (Figures S23 and S24).

**Figure 6.**
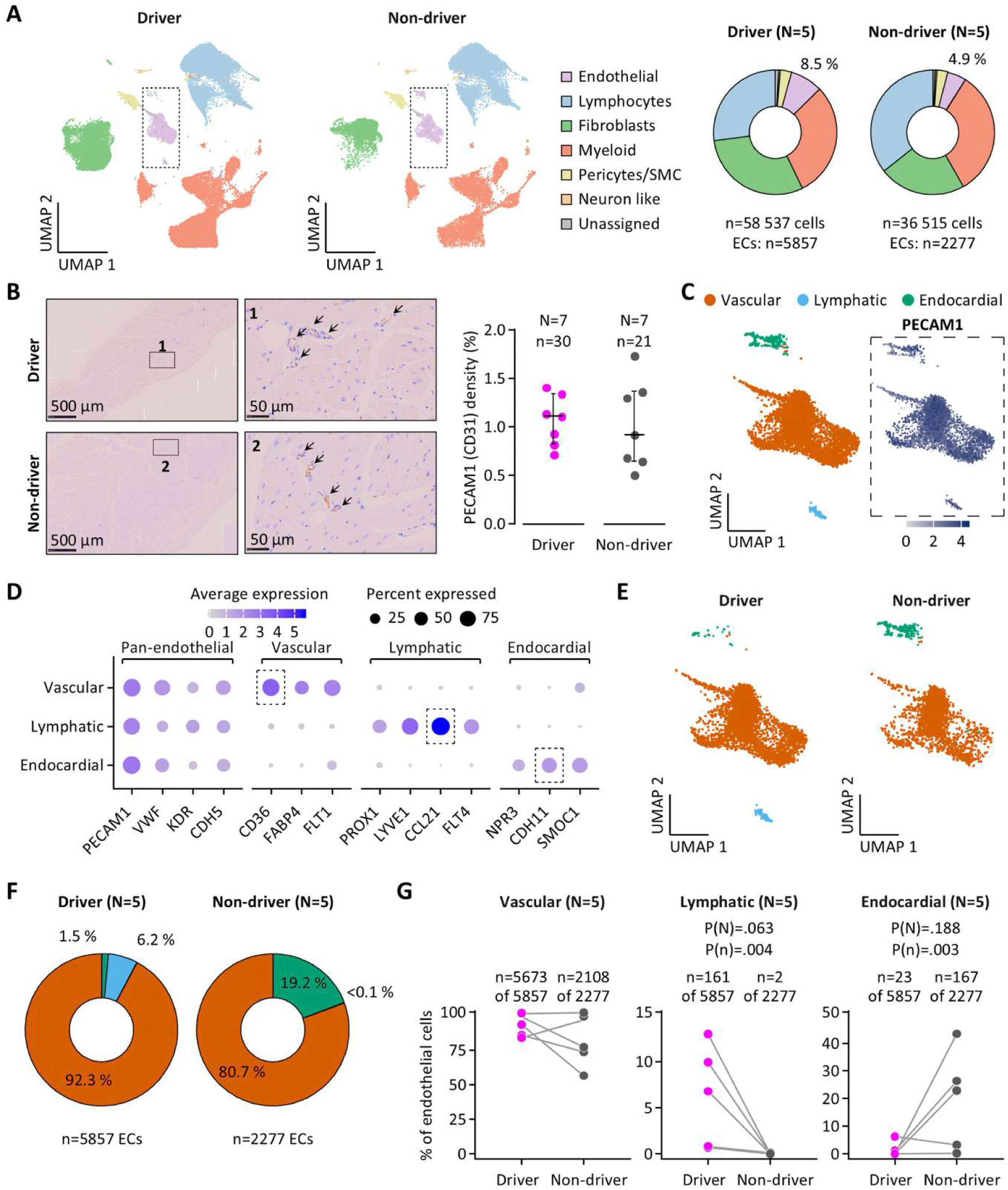
Driver regions exhibit a distinct endothelial cell composition despite preserved vessel density. **A,** Single-cell RNA sequencing (scRNA-seq) of sorted non-myocyte cells from driver and non-driver regions of animals with persistent atrial fibrillation (8.4 [7.8, 9.2] months in self-sustained PsAF, N=5). **Left,** Uniform Manifold Approximation and Projection (UMAP) of all cells by region, colored according to cell population. The dashed box highlights the endothelial cells (ECs). **Right,** cell populations by region depicted by mean of the animal percentages. **B, Left,** representative PECAM1 (CD31) immunostaining of driver and non-driver regions from the same animal; boxes 1 and 2 are shown at higher magnification. Arrows point to vessels. **Right,** CD31+ vessel density for each animal (N=7, number of animals; n, number of regions). Data are shown as individual values with median and interquartile range. **C,** UMAP of ECs according to class: vascular, lymphatic and endocardial. Inset shows PECAM1 expression in all EC classes. **D,** Marker genes for each EC class. Dot size indicates the percentage of cells expressing the gene and color indicates average expression. Dashed boxes indicate the most distinctive marker for each EC class. **E,** UMAP of ECs by class and region. **F,** EC class distribution by region depicted by mean of the animal percentages. **G,** Percentage of each EC class per animal. Lines connect driver and non-driver regions from the same animal (n, ECs of the class; of, total ECs in the region). Statistical analyses were performed using a paired Wilcoxon test on animal-level values (B; P(N) in G) and a generalized linear mixed model on cell counts, with animal and sample included as random effects (P(n) in G). Driver regions included the coronary sinus and, when sampled, a second driver region (superior vena cava or left atrial appendage); the non-driver region was the right atrial free wall. CCL21: C-C motif chemokine ligand 21; CD36: CD36 molecule; CDH5: cadherin 5; CDH11: cadherin 11; FABP4: fatty acid-binding protein 4; FLT1: fms-related receptor tyrosine kinase 1; FLT4: fms-related receptor tyrosine kinase 4; KDR: kinase insert domain receptor; LYVE1: lymphatic vessel endothelial hyaluronan receptor 1; NPR3: natriuretic peptide receptor 3; PECAM1: platelet endothelial cell adhesion molecule 1; PROX1: prospero homeobox 1; SMC: smooth muscle cells; SMOC1: SPARC-related modular calcium-binding protein 1; VWF: von Willebrand factor.

## DISCUSSION

The main findings demonstrate that specific atrial regions involved in AF maintenance exhibit a distinct structural, electrophysiological, metabolic and cellular phenotype adapted to sustain rapid activation over time. Driver regions are characterized by a unique core with enhanced *I*_K1_ and shorter APD than the surrounding non-driver tissue, enabling rapid local activation, while a more fibrotic peripheral zone promotes wave fragmentation and complex fibrillatory conduction. Cardiomyocytes from driver regions display a metabolically efficient phenotype characterized by preserved mitochondrial respiration, resistance to oxidative stress, and a tissue proteomic signature enriched in FA metabolism. Moreover, driver-prone regions exhibit intrinsic features, including higher baseline interstitial fibrosis, shorter repolarization, enrichment of FA metabolism pathways, and a distinctive lymphatic EC composition, collectively supporting a pre-existing substrate that favors driver localization and is further reinforced during PsAF progression. The remarkable similarity of remodeling patterns observed in pigs and patients suggests that these findings are relevant to human AF pathophysiology.

Recent series in patients with PsAF support adjunctive ablation of functionally relevant atrial regions to improve outcomes beyond pulmonary vein isolation alone.^6–8^ Here, we provide new insights into the mechanisms enabling specific atrial regions to sustain faster activation than the surrounding tissue while preserving cellular viability. Notably, the shorter repolarization observed in preferential driver locations of healthy hearts suggests that AF-induced remodeling acts upon a pre-existing electrophysiological substrate. During PsAF, driver regions exhibited higher K_ir_2.2/K_ir_2.3 expression, greater outward *I*_K1_ and shorter APD than non-driver regions. Given that Kir2.3 contributes disproportionately to the outward component of *I*_K1_,^28^ higher K_ir_2.3 expression may link molecular remodeling and accelerated repolarization in driver regions. In computational simulations, enhanced *I*_K1_ in driver regions was sufficient to reproduce APD shortening and the regional frequency gradients observed *in vivo*.

Despite the high energetic demands imposed by rapid activation,^9,29^ driver regions largely preserved mitochondrial respiratory function, whereas non-driver regions exhibited the mitochondrial dysfunction typically associated with AF remodeling.^30^ Consistent with this adaptive phenotype, driver regions displayed lower oxidative stress, reduced NLRP3 inflammasome expression, and proteomic enrichment of pathways related to oxidative phosphorylation, FA metabolism, and cell survival compared with non-driver regions. Together, these findings support a metabolically efficient phenotype that enables sustained driver activity while limiting cardiomyocyte injury. Higher PGC-1α expression in driver regions suggests enhanced mitochondrial biogenesis and FA β-oxidation,^26^ a metabolic program associated with mitochondrial homeostasis and resilience to oxidative stress.^31^ Accordingly, mitochondria from driver regions generated fewer ROS relative to oxygen consumption, which may contribute to the lower expression of the ROS-sensitive NLRP3 inflammasome.^32^ Interestingly, driver regions also exhibited greater activation of the JAK/STAT pathway. Beyond its canonical transcriptional effects, STAT3 has been implicated in regulating mitochondrial complex I activity, redox homeostasis, and cell survival, suggesting a potential role in the adaptive metabolic phenotype of driver regions.^33^ Finally, lower miR-9-5p expression further supports attenuated inflammatory signaling and increased resistance to oxidative injury, consistent with studies linking miR-9-5p downregulation to enhanced cardiac cell survival under stress conditions.^27^

While previous studies demonstrated that AF drivers may localize near fibrotic border zones and generate fibrillatory conduction in surrounding tissue,^34^ the present study further defines their structural organization, establishing that the fastest driver activity originates from a highly viable myocardial core embedded within a more fibrotic transition zone. Driver frequency was directly related to the amount of viable myocardium within this core, linking local tissue integrity to the ability to sustain rapid activation rates.^35^ This organization is consistent with the preserved mitochondrial function and reduced cellular stress observed in driver regions. These findings may have implications for substrate-guided ablation strategies beyond PVI, suggesting that discrete driver sites may correspond to preserved-voltage myocardial islands embedded within a heterogeneous fibrotic substrate detectable by contemporary high-density electroanatomical mapping.^36^

Several limitations warrant consideration. Associations between driver regions and their electrophysiological and metabolic properties do not establish causality, metabolic fluxes were not directly assessed, and the potential contribution of non-cardiomyocyte populations to driver region homeostasis was not specifically addressed. Nevertheless, by defining the integrated biological phenotype of AF drivers, this study provides a new framework for understanding the mechanisms underlying long-term AF maintenance.

## NON-STANDARD ABBREVIATIONS AND ACRONYMS

AER: Atrial electrical remodeling
AF: Atrial fibrillation
APD: Action potential duration
APD_90_: Action potential duration at 90% repolarization
DF: Dominant frequency
FA: Fatty acid
iFM_median_: Median instantaneous frequency modulation
*I*_K1_: Inward rectifier K^+^ current
*I*_Na_: Sodium current
miR-9-5p: MicroRNA-9-5p
NLRP3: NOD-, LRR-, and pyrin domain-containing protein 3
PsAF: Persistent atrial fibrillation
PxAF: Paroxysmal atrial fibrillation
ROS: Reactive oxygen species
snRNA-seq: Single-nucleus RNA sequencing
*Zq*: Standardized log_2_ ratio

## SUPPLEMENTAL MATERIAL

Supplemental Material Document (Detailed Methods, Tables S1-S6, Figures S1-S24, Major Resources Tables, ARRIVE Guidelines)

References 37-57 are related to the Supplemental Material.

## REFERENCES

1. Zoni-Berisso M, Lercari F, Carazza T, Domenicucci S. Epidemiology of atrial fibrillation: European perspective. Clinical epidemiology. 2014;6:213–220. doi: 10.2147/CLEP.S47385

2. Crowley R, Chieng D, Sugumar H, Ling LH, Segan L, William J, Prabhu S, Voskoboinik A, Wong G, Morton JB, et al. Catheter ablation for persistent atrial fibrillation: patterns of recurrence and impact on quality of life and health care utilization. Eur Heart J. 2024;45:2604–2616. doi: 10.1093/eurheartj/ehae291

3. Fink T, Schluter M, Heeger CH, Lemes C, Maurer T, Reissmann B, Riedl J, Rottner L, Santoro F, Schmidt B, et al. Stand-Alone Pulmonary Vein Isolation Versus Pulmonary Vein Isolation With Additional Substrate Modification as Index Ablation Procedures in Patients With Persistent and Long-Standing Persistent Atrial Fibrillation: The Randomized Alster-Lost-AF Trial (Ablation at St. Georg Hospital for Long-Standing Persistent Atrial Fibrillation). Circ Arrhythm Electrophysiol. 2017;10. doi: 10.1161/CIRCEP.117.005114

4. Quintanilla JG, Alfonso-Almazan JM, Perez-Castellano N, Pandit SV, Jalife J, Perez-Villacastin J, Filgueiras-Rama D. Instantaneous Amplitude and Frequency Modulations Detect the Footprint of Rotational Activity and Reveal Stable Driver Regions as Targets for Persistent Atrial Fibrillation Ablation. Circ Res. 2019;125:609–627. doi: 10.1161/CIRCRESAHA.119.314930

5. Quintanilla JG, Shpun S, Jalife J, Filgueiras-Rama D. Novel approaches to mechanism-based atrial fibrillation ablation. Cardiovasc Res. 2021;117:1662–1681. doi: 10.1093/cvr/cvab108

6. Franco E, Lozano-Granero C, Matia Frances R, Hernandez-Madrid A, Sanchez I, Zamorano JL, Moreno J. Subjective identification and ablation of drivers improves rhythm control in patients with persistent atrial fibrillation. The CHAOS-AF study. Rev Esp Cardiol (Engl Ed). 2024;77:723–733. doi: 10.1016/j.rec.2024.01.005

7. Deisenhofer I, Albenque JP, Busch S, Gitenay E, Mountantonakis SE, Roux A, Horvilleur J, Bakouboula B, Oza S, Abbey S, et al. Artificial intelligence for individualized treatment of persistent atrial fibrillation: a randomized controlled trial. Nature medicine. 2025. doi: 10.1038/s41591-025-03517-w

8. Simon-Chica A, Quintanilla JG, Torroja C, Couselo-Seijas M, Toda H, Lee P, Benguria A, Revilla C, Redondo-Rodriguez A, Alfonso-Almazan JM, et al. Cardiac Macrophages and Fibroblasts Modulate Atrial Fibrillation Maintenance. Circ Res. 2026;138:e326291. doi: 10.1161/CIRCRESAHA.125.326291

9. Marchandise S, Roelants V, Raoult T, Garnir Q, Scavee C, Varnavas V, Wauters A, Gruson D, Nellessen E, Hesse M, et al. Left Atrial Glucose Metabolism Evaluation by (18)F-FDG-PET in Persistent Atrial Fibrillation and in Sinus Rhythm. JACC Basic to translational science. 2024;9:459–471. doi: 10.1016/j.jacbts.2023.11.001

10. Enriquez-Vazquez D, Quintanilla JG, Garcia-Escolano A, Couselo-Seijas M, Simon-Chica A, Lee P, Alfonso-Almazan JM, Mahia P, Redondo-Rodriguez A, Modrego J, et al. Non-invasive electromechanical assessment during atrial fibrillation identifies underlying atrial myopathy alterations with early prognostic value. Nature communications. 2023;14:4613. doi: 10.1038/s41467-023-40196-y

11. Van Gelder IC, Rienstra M, Bunting KV, Casado-Arroyo R, Caso V, Crijns H, De Potter TJR, Dwight J, Guasti L, Hanke T, et al. 2024 ESC Guidelines for the management of atrial fibrillation developed in collaboration with the European Association for Cardio-Thoracic Surgery (EACTS). Eur Heart J. 2024;45:3314–3414. doi: 10.1093/eurheartj/ehae176

12. Qureshi NA, Kim SJ, Cantwell CD, Afonso VX, Bai W, Ali RL, Shun-Shin MJ, Malcolme-Lawes LC, Luther V, Leong KMW, et al. Voltage during atrial fibrillation is superior to voltage during sinus rhythm in localizing areas of delayed enhancement on magnetic resonance imaging: An assessment of the posterior left atrium in patients with persistent atrial fibrillation. Heart Rhythm. 2019;16:1357–1367. doi: 10.1016/j.hrthm.2019.05.032

13. Ponce-Balbuena D, Guerrero-Serna G, Valdivia CR, Caballero R, Diez-Guerra FJ, Jimenez-Vazquez EN, Ramirez RJ, Monteiro da Rocha A, Herron TJ, Campbell KF, et al. Cardiac Kir2.1 and Na(V)1.5 Channels Traffic Together to the Sarcolemma to Control Excitability. Circ Res. 2018;122:1501–1516. doi: 10.1161/CIRCRESAHA.117.311872

14. Navarro P, Trevisan-Herraz M, Bonzon-Kulichenko E, Nunez E, Martinez-Acedo P, Perez-Hernandez D, Jorge I, Mesa R, Calvo E, Carrascal M, et al. General statistical framework for quantitative proteomics by stable isotope labeling. J Proteome Res. 2014;13:1234–1247. doi: 10.1021/pr4006958

15. Garcia-Marques F, Trevisan-Herraz M, Martinez-Martinez S, Camafeita E, Jorge I, Lopez JA, Mendez-Barbero N, Mendez-Ferrer S, Del Pozo MA, Ibanez B, et al. A Novel Systems-Biology Algorithm for the Analysis of Coordinated Protein Responses Using Quantitative Proteomics. Mol Cell Proteomics. 2016;15:1740–1760. doi: 10.1074/mcp.M115.055905

16. Trevisan-Herraz M, Bagwan N, Garcia-Marques F, Rodriguez JM, Jorge I, Ezkurdia I, Bonzon-Kulichenko E, Vazquez J. SanXoT: a modular and versatile package for the quantitative analysis of high-throughput proteomics experiments. Bioinformatics. 2019;35:1594–1596. doi: 10.1093/bioinformatics/bty815

17. Rodriguez JM, Jorge I, Martinez-Val A, Barrero-Rodriguez R, Magni R, Nunez E, Laguillo A, Devesa CA, Lopez JA, Camafeita E, et al. iSanXoT: A standalone application for the integrative analysis of mass spectrometry-based quantitative proteomics data. Comput Struct Biotechnol J. 2024;23:452–459. doi: 10.1016/j.csbj.2023.12.034

18. Huang DW, Sherman BT, Tan Q, Collins JR, Alvord WG, Roayaei J, Stephens R, Baseler MW, Lane HC, Lempicki RA. The DAVID Gene Functional Classification Tool: a novel biological module-centric algorithm to functionally analyze large gene lists. Genome Biol. 2007;8:R183. doi: 10.1186/gb-2007-8-9-r183

19. Quintanilla JG, Moreno J, Archondo T, Usandizaga E, Molina-Morua R, Rodriguez-Bobada C, Gonzalez P, Garcia-Torrent MJ, Filgueiras-Rama D, Perez-Castellano N, et al. Increased intraventricular pressures are as harmful as the electrophysiological substrate of heart failure in favoring sustained reentry in the swine heart. Heart rhythm. 2015;12:2172–2183. doi: 10.1016/j.hrthm.2015.05.017

20. Lee P, Quintanilla JG, Alfonso-Almazan JM, Galan-Arriola C, Yan P, Sanchez-Gonzalez J, Perez-Castellano N, Perez-Villacastin J, Ibanez B, Loew LM, et al. In vivo ratiometric optical mapping enables high-resolution cardiac electrophysiology in pig models. Cardiovasc Res. 2019;115:1659–1671. doi: 10.1093/cvr/cvz039

21. Grandi E, Pandit SV, Voigt N, Workman AJ, Dobrev D, Jalife J, Bers DM. Human atrial action potential and Ca2+ model: sinus rhythm and chronic atrial fibrillation. Circ Res. 2011;109:1055–1066. doi: 10.1161/CIRCRESAHA.111.253955

22. Martins RP, Kaur K, Hwang E, Ramirez RJ, Willis BC, Filgueiras-Rama D, Ennis SR, Takemoto Y, Ponce-Balbuena D, Zarzoso M, et al. Dominant frequency increase rate predicts transition from paroxysmal to long-term persistent atrial fibrillation. Circulation. 2014;129:1472–1482. doi: 10.1161/CIRCULATIONAHA.113.004742

23. Lillo-Castellano JM, Gonzalez-Ferrer JJ, Marina-Breysse M, Martinez-Ferrer JB, Perez-Alvarez L, Alzueta J, Martinez JG, Rodriguez A, Rodriguez-Perez JC, Anguera I, et al. Personalized monitoring of electrical remodelling during atrial fibrillation progression via remote transmissions from implantable devices. Europace. 2020;22:704–715. doi: 10.1093/europace/euz331

24. Ravassa S, Ballesteros G, Lopez B, Ramos P, Bragard J, Gonzalez A, Moreno MU, Querejeta R, Vives E, Garcia-Bolao I, et al. Combination of Circulating Type I Collagen-Related Biomarkers Is Associated With Atrial Fibrillation. J Am Coll Cardiol. 2019;73:1398–1410. doi: 10.1016/j.jacc.2018.12.074

25. Stroschein SL, Wang W, Zhou S, Zhou Q, Luo K. Negative feedback regulation of TGF-beta signaling by the SnoN oncoprotein. Science. 1999;286:771–774. doi: 10.1126/science.286.5440.771

26. Lehman JJ, Barger PM, Kovacs A, Saffitz JE, Medeiros DM, Kelly DP. Peroxisome proliferator-activated receptor gamma coactivator-1 promotes cardiac mitochondrial biogenesis. J Clin Invest. 2000;106:847–856. doi: 10.1172/JCI10268

27. Xiao Y, Zhang Y, Chen Y, Li J, Zhang Z, Sun Y, Shen H, Zhao Z, Huang Z, Zhang W, et al. Inhibition of MicroRNA-9-5p Protects Against Cardiac Remodeling Following Myocardial Infarction in Mice. Hum Gene Ther. 2019;30:286–301. doi: 10.1089/hum.2018.059

28. Dhamoon AS, Pandit SV, Sarmast F, Parisian KR, Guha P, Li Y, Bagwe S, Taffet SM, Anumonwo JM. Unique Kir2.x properties determine regional and species differences in the cardiac inward rectifier K+ current. Circ Res. 2004;94:1332–1339. doi: 10.1161/01.RES.0000128408.66946.67

29. van Bragt KA, Nasrallah HM, Kuiper M, Luiken JJ, Schotten U, Verheule S. Atrial supply-demand balance in healthy adult pigs: coronary blood flow, oxygen extraction, and lactate production during acute atrial fibrillation. Cardiovasc Res. 2014;101:9–19. doi: 10.1093/cvr/cvt239

30. Boehmer AA, Ninni S, Heijman J, Dobrev D, Nattel S. The clinical pathophysiology of atrial fibrillation: outstanding questions from bedside to bench and back. Physiol Rev. 2026;106:1055–1121. doi: 10.1152/physrev.00020.2025

31. Weir HJ, Yao P, Huynh FK, Escoubas CC, Goncalves RL, Burkewitz K, Laboy R, Hirschey MD, Mair WB. Dietary Restriction and AMPK Increase Lifespan via Mitochondrial Network and Peroxisome Remodeling. Cell Metab. 2017;26:884–896 e885. doi: 10.1016/j.cmet.2017.09.024

32. Zhou R, Yazdi AS, Menu P, Tschopp J. A role for mitochondria in NLRP3 inflammasome activation. Nature. 2011;469:221–225. doi: 10.1038/nature09663

33. Lahiri T, Brambilla L, Andrade J, Askenazi M, Ueberheide B, Levy DE. Mitochondrial STAT3 regulates antioxidant gene expression through complex I-derived NAD in triple negative breast cancer. Mol Oncol. 2021;15:1432–1449. doi: 10.1002/1878-0261.12928

34. Hansen BJ, Zhao J, Csepe TA, Moore BT, Li N, Jayne LA, Kalyanasundaram A, Lim P, Bratasz A, Powell KA, et al. Atrial fibrillation driven by micro-anatomic intramural re-entry revealed by simultaneous sub-epicardial and sub-endocardial optical mapping in explanted human hearts. Eur Heart J. 2015;36:2390–2401. doi: 10.1093/eurheartj/ehv233

35. Swartz MF, Fink GW, Lutz CJ, Taffet SM, Berenfeld O, Vikstrom KL, Kasprowicz K, Bhatta L, Puskas F, Kalifa J, et al. Left versus right atrial difference in dominant frequency, K(+) channel transcripts, and fibrosis in patients developing atrial fibrillation after cardiac surgery. Heart Rhythm. 2009;6:1415–1422. doi: 10.1016/j.hrthm.2009.06.018

36. Knecht S, Schlageter V, Badertscher P, Krisai P, Jousset F, Kuffer T, Madaffari A, Schaer B, Osswald S, Sticherling C, et al. Atrial substrate characterization based on bipolar voltage electrograms acquired with multipolar, focal and mini-electrode catheters. Europace. 2023;25. doi: 10.1093/europace/euad127

37. Efimov IR, Huang DT, Rendt JM, Salama G. Optical mapping of repolarization and refractoriness from intact hearts. Circulation. 1994;90:1469–1480. doi: 10.1161/01.cir.90.3.1469

38. Cruz FM, Macias A, Moreno-Manuel AI, Gutierrez LK, Vera-Pedrosa ML, Martinez-Carrascoso I, Sanchez Perez P, Ruiz Robles JM, Bermudez-Jimenez FJ, Diaz-Agustin A, et al. Extracellular Kir2.1(C122Y) Mutant Upsets Kir2.1-PIP(2) Bonds and Is Arrhythmogenic in Andersen-Tawil Syndrome. Circ Res. 2024;134:e52–e71. doi: 10.1161/CIRCRESAHA.123.323895

39. Socuellamos PG, Macias A, de Benito-Bueno A, Cruz FM, Redondo-Moya M, Coronado MJ, Ramil E, Rosado S, Rios-Rosado EC, Valencia-Avezuela M, et al. Lgi3-4 proteins modulate the KV1.5 channelosome and are potential therapeutic targets for atrial fibrillation. Cardiovasc Res. 2026;122:874–891. doi: 10.1093/cvr/cvag049

40. Germain PL, Lun A, Garcia Meixide C, Macnair W, Robinson MD. Doublet identification in single-cell sequencing data using scDblFinder. F1000Res. 2021;10:979. doi: 10.12688/f1000research.73600.2

41. Kalucka J, de Rooij L, Goveia J, Rohlenova K, Dumas SJ, Meta E, Conchinha NV, Taverna F, Teuwen LA, Veys K, et al. Single-Cell Transcriptome Atlas of Murine Endothelial Cells. Cell. 2020;180:764–779 e720. doi: 10.1016/j.cell.2020.01.015

42. Paik DT, Tian L, Williams IM, Rhee S, Zhang H, Liu C, Mishra R, Wu SM, Red-Horse K, Wu JC. Single-Cell RNA Sequencing Unveils Unique Transcriptomic Signatures of Organ-Specific Endothelial Cells. Circulation. 2020;142:1848–1862. doi: 10.1161/CIRCULATIONAHA.119.041433

43. Kovacic JC, Dimmeler S, Harvey RP, Finkel T, Aikawa E, Krenning G, Baker AH. Endothelial to Mesenchymal Transition in Cardiovascular Disease: JACC State-of-the-Art Review. J Am Coll Cardiol. 2019;73:190–209. doi: 10.1016/j.jacc.2018.09.089

44. Piera-Velazquez S, Jimenez SA. Endothelial to Mesenchymal Transition: Role in Physiology and in the Pathogenesis of Human Diseases. Physiol Rev. 2019;99:1281–1324. doi: 10.1152/physrev.00021.2018

45. Tang J, Zhang H, He L, Huang X, Li Y, Pu W, Yu W, Zhang L, Cai D, Lui KO, et al. Genetic Fate Mapping Defines the Vascular Potential of Endocardial Cells in the Adult Heart. Circ Res. 2018;122:984–993. doi: 10.1161/CIRCRESAHA.117.312354

46. Kanemaru K, Cranley J, Muraro D, Miranda AMA, Ho SY, Wilbrey-Clark A, Patrick Pett J, Polanski K, Richardson L, Litvinukova M, et al. Spatially resolved multiomics of human cardiac niches. Nature. 2023;619:801–810. doi: 10.1038/s41586-023-06311-1

47. Yang J, Tan H, Sun M, Chen R, Jian Z, Song Y, Zhang J, Bian S, Zhang B, Zhang Y, et al. Single-cell RNA sequencing reveals a mechanism underlying the susceptibility of the left atrial appendage to intracardiac thrombogenesis during atrial fibrillation. Clin Transl Med. 2023;13:e1297. doi: 10.1002/ctm2.1297

48. Ruifrok AC, Johnston DA. Quantification of histochemical staining by color deconvolution. Anal Quant Cytol Histol. 2001;23:291–299.

49. Livak KJ, Schmittgen TD. Analysis of relative gene expression data using real-time quantitative PCR and the 2(-Delta Delta C(T)) Method. Methods. 2001;25:402–408. doi: 10.1006/meth.2001.1262

50. Wu CC, Tsantilas KA, Park J, Plubell D, Sanders JA, Naicker P, Govender I, Buthelezi S, Stoychev S, Jordaan J, et al. Enrichment of extracellular vesicles using Mag-Net for the analysis of the plasma proteome. Nature communications. 2025;16:5447. doi: 10.1038/s41467-025-60595-7

51. Pino LK, Just SC, MacCoss MJ, Searle BC. Acquiring and Analyzing Data Independent Acquisition Proteomics Experiments without Spectrum Libraries. Mol Cell Proteomics. 2020;19:1088–1103. doi: 10.1074/mcp.P119.001913

52. Eng JK, Hoopmann MR, Jahan TA, Egertson JD, Noble WS, MacCoss MJ. A deeper look into Comet--implementation and features. J Am Soc Mass Spectrom. 2015;26:1865–1874. doi: 10.1007/s13361-015-1179-x

53. Choi H, Nesvizhskii AI. Semisupervised model-based validation of peptide identifications in mass spectrometry-based proteomics. J Proteome Res. 2008;7:254–265. doi: 10.1021/pr070542g

54. Smyth GK. Linear models and empirical bayes methods for assessing differential expression in microarray experiments. Stat Appl Genet Mol Biol. 2004;3:Article3. doi: 10.2202/1544-6115.1027

55. Grandi E, Dobrev D, Heijman J. Computational modeling: What does it tell us about atrial fibrillation therapy? Int J Cardiol. 2019;287:155–161. doi: 10.1016/j.ijcard.2019.01.077

56. Heidenreich EA, Ferrero JM, Doblare M, Rodriguez JF. Adaptive macro finite elements for the numerical solution of monodomain equations in cardiac electrophysiology. Ann Biomed Eng. 2010;38:2331–2345. doi: 10.1007/s10439-010-9997-2

57. Althoff TF, Anderson RH, Goetz C, Petersen SE, Diaz PM, Nijveldt R, Maurovich-Horvat P, Bax J, Hussain S, Schmidt C, et al. Regionalization of the atria for 3D electroanatomical mapping, cardiac imaging, and computational modelling: a clinical consensus statement of the European Heart Rhythm Association and the European Association of Cardiovascular Imaging of the ESC. Europace. 2025;27. doi: 10.1093/europace/euaf134

